# Defining the interplay and interaction of cytoskeleton-associated proteins uncovers a coordinated cytokinesis-regulatory protein network in trypanosomes

**DOI:** 10.64898/2026.12.09.772583

**Authors:** Phu Van Nguyen, Huiqing Hu, Qing Zhou, Ziyin Li

## Abstract

The microtubule cytoskeleton of *Trypanosoma brucei* determines cell morphology and form, and controls organelle positioning and cell division through an orchestrated action of numerous cytoskeleton-associated motor and non-motor proteins. We previously identified and characterized a cohort of kinetoplastid-specific cytoskeleton-associated proteins (CAPs) that are involved in cleavage furrow placement and cleavage furrow ingression in *T. brucei*. However, whether these CAPs function independently or in a coordinated regulatory network remains unclear. Here, we systematically analyzed the functional interplay, the *in situ* proximal interaction, and the *in vivo* interaction among the cytokinesis-regulatory CAPs. Using negative stain immunogold electron microscopy, we showed that these CAPs associate with the microtubule lattice and the inter-microtubule crosslinking fibrils of the cytoskeleton. Further, we discovered a functional interdependency between four pairs of cytokinesis-regulatory CAPs, and a functional dependency of distinct groups of CAPs on six essential cytokinesis-regulatory CAPs. Finally, we identified *in situ* proximal interactions between twenty-one pairs of CAPs by proximity ligation assay and *in vivo* interactions between eleven pairs of CAPs by co-immunoprecipitation. Together, these results uncover a network of cytoskeleton-associated proteins that coordinate to promote cytokinesis in trypanosomes and underscore the requirement of the microtubule cytoskeleton and its associated proteins for cleavage furrow placement and ingression in this early divergent eukaryote.

## Introduction

*Trypanosoma brucei* belongs to the kinetoplastid group of parasites, which also include *Trypanosoma cruzi* and *Leishmania spp*., and causes sleeping sickness in humans and nagana in cattle, posing threats to both public health and economy in sub-Saharan Africa. This parasite alternates between the insect vector and the mammalian host and has multiple morphologically distinct life cycle forms during its life cycle transitions between the insect vector and the mammalian host. The cytoskeleton of *T. brucei* is defined by a corset of subpellicular microtubules, which plays critical roles in cell morphogenesis, organelle positioning, and cytokinesis (1, 2). The subpellicular microtubules, which form a helical cage-like structure along the longitudinal cell axis, are polarly arranged towards the cell posterior (3). During the cell cycle, the cytoskeleton is duplicated semi-conservatively (4, 5) through a templated biogenesis mechanism, with the newly assembled microtubules being inserted into the existing subpellicular microtubule array (6). Upon cell division, each of the daughter cells inherits a complete subpellicular microtubule array that contains both existing microtubules and newly assembled microtubules (4).

*T. brucei* proliferates inside the midgut of the insect vector tsetse fly and the bloodstream of mammals through binary fission along the longitudinal cell axis between the new-flagellum daughter (NFD) cell, i.e., the daughter cell that inherits the newly assembled flagellum, and the old-flagellum daughter (OFD) cell, i.e., the daughter cell that inherits the existing flagellum. Cytokinesis occurs along the cell division fold, which is pre-formed through membrane invagination, and cleavage furrow ingression proceeds unidirectionally from the anterior tip of the NFD cell towards the nascent posterior of the OFD cell (5). The cytokinesis regulatory pathway in *T. brucei* comprises evolutionarily conserved and trypanosome-specific proteins, which act in concert at the anterior tip of the NFD cell and the ingressing cleavage furrow to regulate cytokinesis initiation, progression, and completion (7–20). The evolutionarily conserved regulatory proteins include the Polo-like kinase homolog TbPLK (9, 10), the Aurora B kinase homolog TbAUK1 (7, 8), and the microtubule-severing enzyme complex katanin60-katanin80 (14). The trypanosome-specific regulators include a protein phosphatase named KPP1, two kinesin motor proteins named KLIF and KIN13-5, and a cohort of proteins with unknown biochemical functions (14–19, 21, 22). Analysis of the functional interplay among these cytokinesis regulators places CIF4 and FPRC at the most upstream position of the cytokinesis regulatory pathway (19), and reveals CIF1 as a master regulator of cytokinesis, acting downstream of CIF4 and FPRC and recruiting all of the other known cytokinesis regulators (14–17).

Cytokinesis in *T. brucei* also requires a subset of kinetoplastid-specific cytoskeleton-associated proteins (CAPs), which are proximal partners of KLIF and regulate cleavage furrow ingression through the control of KLIF localization and cleavage furrow placement through unknown mechanisms (23). Additional CAPs that regulate cytokinesis in *T. brucei* include TbAIR9, which is required for cleavage furrow placement (24), Kharon, which appears to be involved in cleavage furrow ingression (25), and some other CAP proteins (26, 27). TbAIR9 forms a complex with two kinetoplastid-specific proteins named PAVE1 and PAVE2 and maintains the localization of PAVE1 and certain CAPs at specific subdomains of the cytoskeleton (28). Kharon appears to be a multifunctional protein, associating with several cytoskeletal components and promoting flagellar membrane protein trafficking, spindle formation, and cytokinesis (25). Given that these cytokinesis-regulatory CAPs associate with the cytoskeleton, it remains unknown whether they function independently or act in a coordinated manner to promote cytokinesis.

In this report, we investigated the subcellular localization at the ultra-structural level, the functional interplay, the *in situ* proximal interaction, and the *in vivo* interaction among a selected set of CAPs, which are proximal neighbors of the cytokinesis regulator KLIF and some of which are known to regulate cytokinesis. We identified functional interdependency, functional dependency, *in situ* proximal interaction, and *in vivo* complex formation between certain CAPs. The results uncover a network of cytoskeleton-associated protein that coordinate to regulate cytokinesis in *T. brucei* and highlight the essential contribution of the microtubule cytoskeleton and its associated proteins to cleavage furrow placement and ingression in this early divergent eukaryote.

## Results

### Ultra-structural localization of CAPs by negative stain immunogold electron microscopy

We and others have previously identified a subset of CAPs that are required for either cleavage furrow ingression or cleavage furrow placement in the procyclic form of *T. brucei* (23–26). These CAPs include TbAIR9, which is a homolog of the plant AIR9 protein (24), a kinetoplastid-specific protein named Kharon (25), and several other CAPs that are proximal neighbors of the cytokinesis regulator KLIF (23) (Fig. 1A). Using immunofluorescence microscopy, these proteins were previously localized to the entire cytoskeleton, the anterior and the dorsal edge of the cytoskeleton, the entire cytoskeleton with posterior or anterior enrichment, or the entire cytoskeleton with the enrichment in the hook complex area (Fig. 1A). However, it remains unclear whether these proteins associate with cytoskeletal microtubules. To test this possibility, we performed negative stain immunogold electron microscopy (iEM) using detergent-extracted cytoskeleton of *T. brucei* cells expressing endogenously triple HA-tagged CAPs. We chose the nine CAPs that were previously reported to be involved in cytokinesis for the iEM experiments, which showed that all these cytokinesis-regulatory CAPs were detected on the microtubule lattice (yellow arrows) and the inter-microtubule crosslinking fibrils (red arrows) of the subpellicular microtubule array (Fig. 1B). These results demonstrated that these cytokinesis-regulatory CAPs associate with cytoskeletal microtubules, where they may modulate the microtubule cytoskeleton during cytokinesis to impact cleavage furrow ingression or cleavage furrow placement.

**Figure 1.**
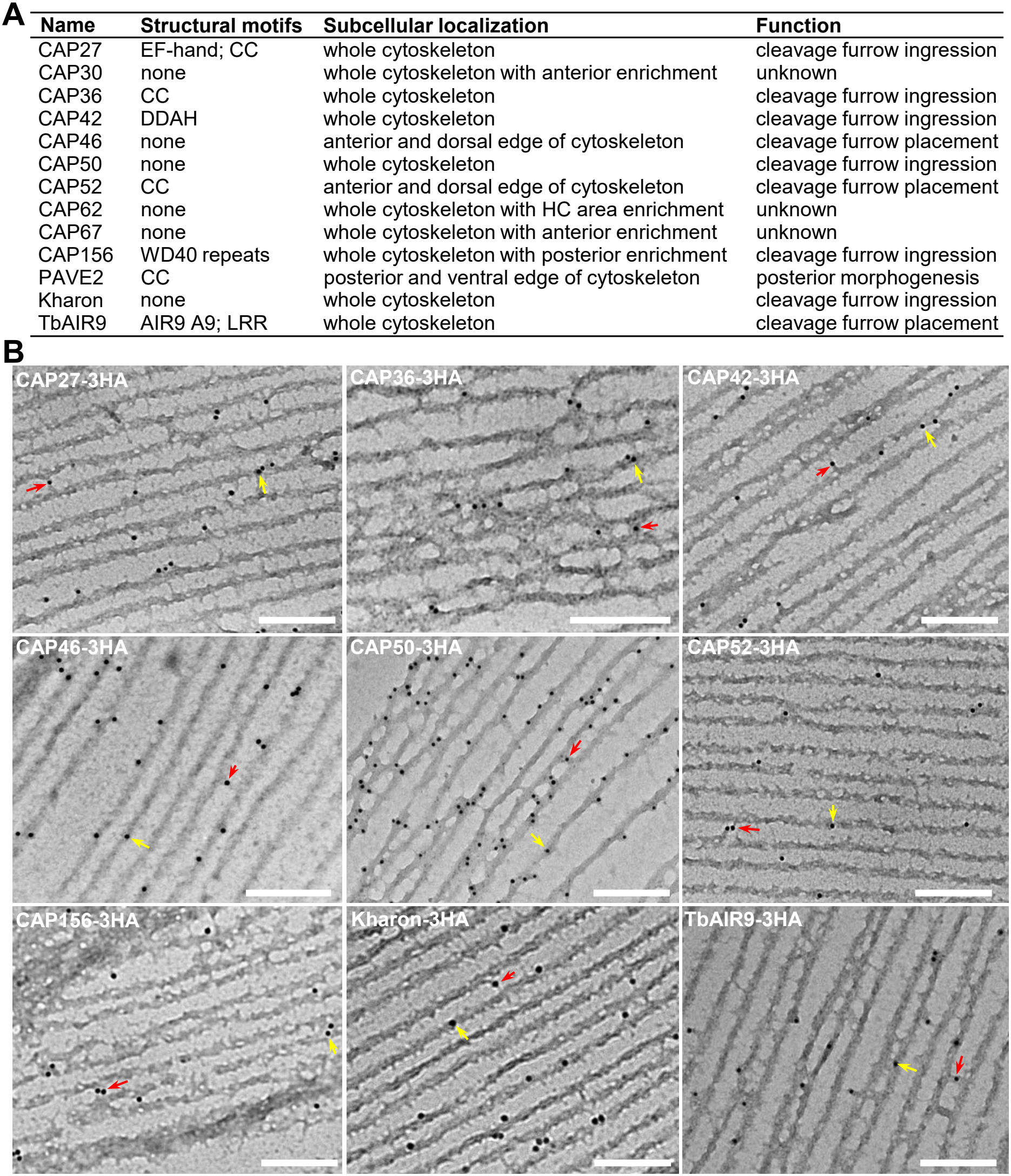
Trypanosome cytoskeleton-associated proteins bind to the subpellicular microtubule corset. (**A**). List of CAPs identified as proximal partners of the cytokinesis regulator KLIF in *T. brucei*. CC: coiled coil; DDAH: dimethylarginine dimethylaminohydrolase; WD40: tryptophan-aspartic acid repeats; LRR: Leucine-rich repeats. (**B**). Localization of cytokinesis-regulatory CAPs in detergent-extracted cytoskeletons of *T. brucei* cells by negative stain immunogold electron microscopy. Red arrows indicate the binding of CAPs to the inter-microtubule crosslinking fibrils, and yellow arrows indicate the binding of CAPs to the microtubule lattice. Scale bar: 200 nm.

### Effect of CAP46 knockdown on the stability and cytoskeleton distribution of CAPs

Among the nine cytokinesis-regulatory CAPs (Fig. 1A), knockdown of four of them, CAP46, CAP50, TbAIR9, and Kharon, causes strong growth/cytokinesis defects (23–26), suggesting their essentiality in cell viability. Knockdown of CAP36 and CAP42 each causes moderate growth defects using the pZJM RNAi construct (23), but we further showed that knockdown of CAP36 and CAP42 using the stem-loop RNAi construct caused strong growth defects (Fig. S1A, B). Therefore, these six essential CAPs (CAP46, CAP50, TbAIR9, Kharon, CAP36, and CAP42) were selected to investigate the effect of their knockdown on the stability and/or cytoskeleton distribution of the CAPs that were identified as proximal neighbors of KLIF (23). We first investigated CAP46, which is a coiled-coil motif-containing protein that localizes to the anterior and dorsal edge of the cytoskeleton, interacts with CAP52 *in vivo*, and is required for maintaining CAP52 stability (23). To characterize the potential effect of CAP46 depletion on other CAPs, they were each endogenously epitope-tagged in the CAP46 RNAi cell line, and the effect of CAP46 knockdown on these CAPs was examined by western blotting (for all the CAPs) and immunofluorescence microscopy (for those CAPs that are enriched at certain subdomains of the cytoskeleton). To exclude the potential secondary effects on these CAPs, only the reduction of the protein level of these CAPs that occurred at early time points (day one or day two) of CAP46 RNAi was considered to be genuinely affected by CAP46 RNAi. Based on this criterion, we found that knockdown of CAP46 reduced the protein level of CAP30, CAP42, CAP62, and CAP67, but not CAP27, CAP36, CAP50, CAP156, TbAIR9, and Kharon (Fig. 2A, B). We also found that CAP46 RNAi exerted no effect on PAVE2 protein level but disrupted its enrichment in the posterior region of the cytoskeleton, causing the spread of PAVE2 to the entire cytoskeleton (Fig. 2C, D). Therefore, CAP46 is required for maintaining the stability of CAP30, CAP42, CAP62, and CAP67 and for maintaining the enrichment of PAVE2 in the posterior region of the cytoskeleton (Fig. 2E).

**Figure 2.**
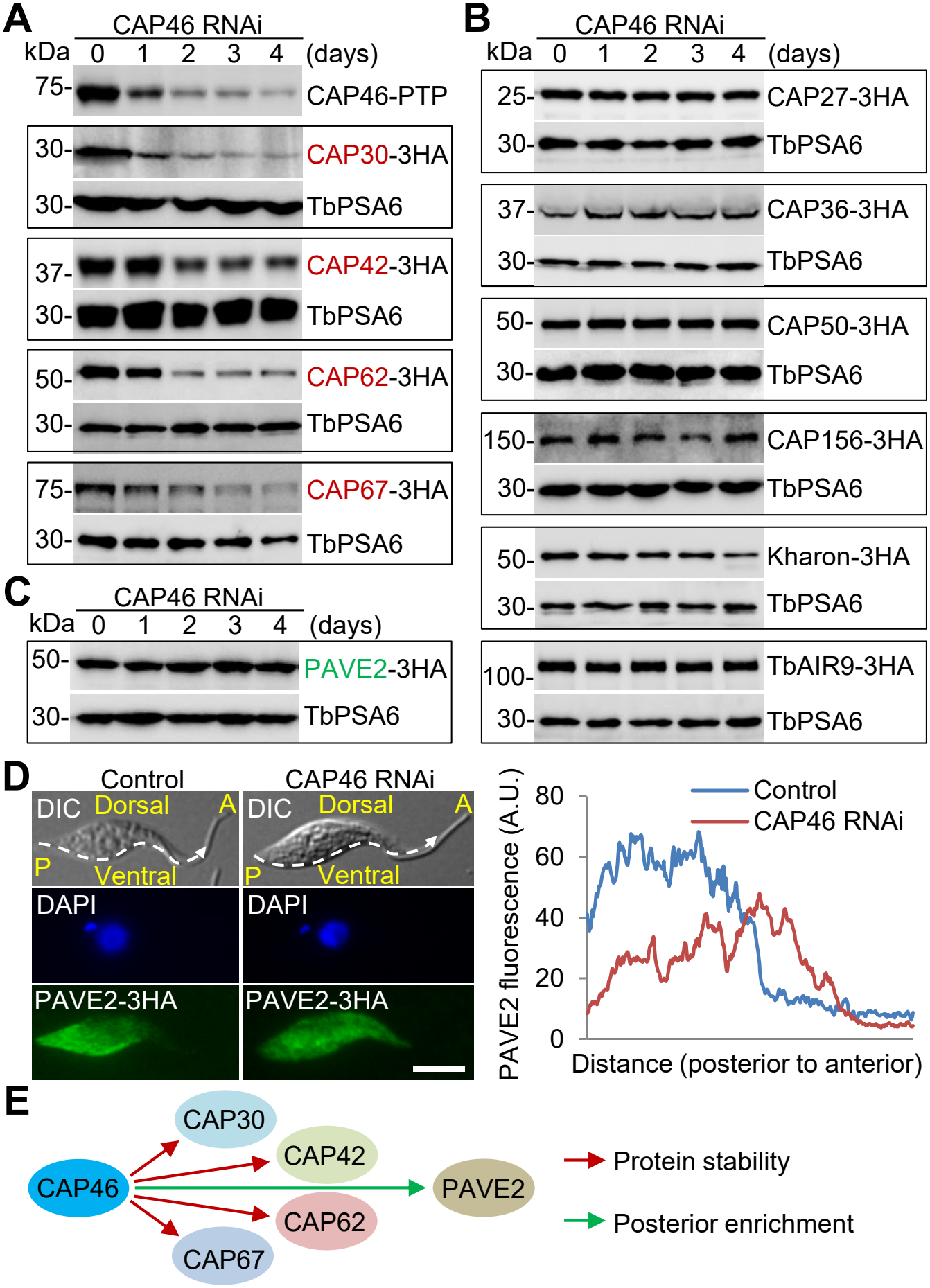
Effect of CAP46 depletion on the stability and subcellular distribution of the KLIF-proximal CAPs. (**A**). CAP46 depletion caused the destabilization of CAP30, CAP42, CAP62, and CAP67. TbPSA6 served as a loading control. (**B**). CAP46 depletion caused no detectable effects on CAP27, CAP36, CAP50, CAP156, TbAIR9, and Kharon. TbPSA6 served as a loading control. (**C, D**). CAP46 depletion caused no effects on PAVE2 stability (**C**) but disrupted its distribution on the cytoskeleton (**D**). P: posterior; A: anterior. Scale bar: 5 µm. (**E**). Summary of the effect of CAP46 depletion on CAP30, CAP42, CAP62, CAP67, and PAVE2.

### Dependency on TbAIR9 for the stability and cytoskeleton distribution of CAPs

A previous study reported that TbAIR9 knockdown disrupted the distribution of PAVE1, CAP46, and an unnamed CAP on the cytoskeleton (28), raising the question of whether knockdown of TbAIR9 may affect other CAPs. To test this possibility, we first generated a TbAIR9 RNAi cell line, which had strong growth defects when induced with tetracycline (Fig. S1C). Subsequently, we endogenously tagged the KLIF-proximal CAPs with a C-terminal triple HA epitope in the TbAIR9 RNAi cell line for western blotting and immunofluorescence microscopy. Because PAVE2 forms a complex with PAVE1 (28), we predict that PAVE2 will be similarly affected by TbAIR9 knockdown; thus, PAVE2 was excluded. Knockdown of TbAIR9 caused a reduction in the protein level of CAP46, CAP52, CAP67, and CAP156, but not CAP27, CAP36, CAP42, CAP50, CAP62, and Kharon (Fig. 3A, B). Depletion of TbAIR9 had no effect on the protein level of CAP30 (Fig. 3C), but it disrupted the enrichment of CAP30 in the anterior region of the cytoskeleton, resulting in the enrichment of CAP30 in both the posterior and the anterior regions of the cytoskeleton (Fig. 3D). Overall, these results suggest that TbAIR9 is required for maintaining the stability of CAP46, CAP52, CAP67, and CAP156 and for maintaining the enrichment of CAP30 in the anterior region of the cytoskeleton (Fig. 3E).

**Figure 3.**
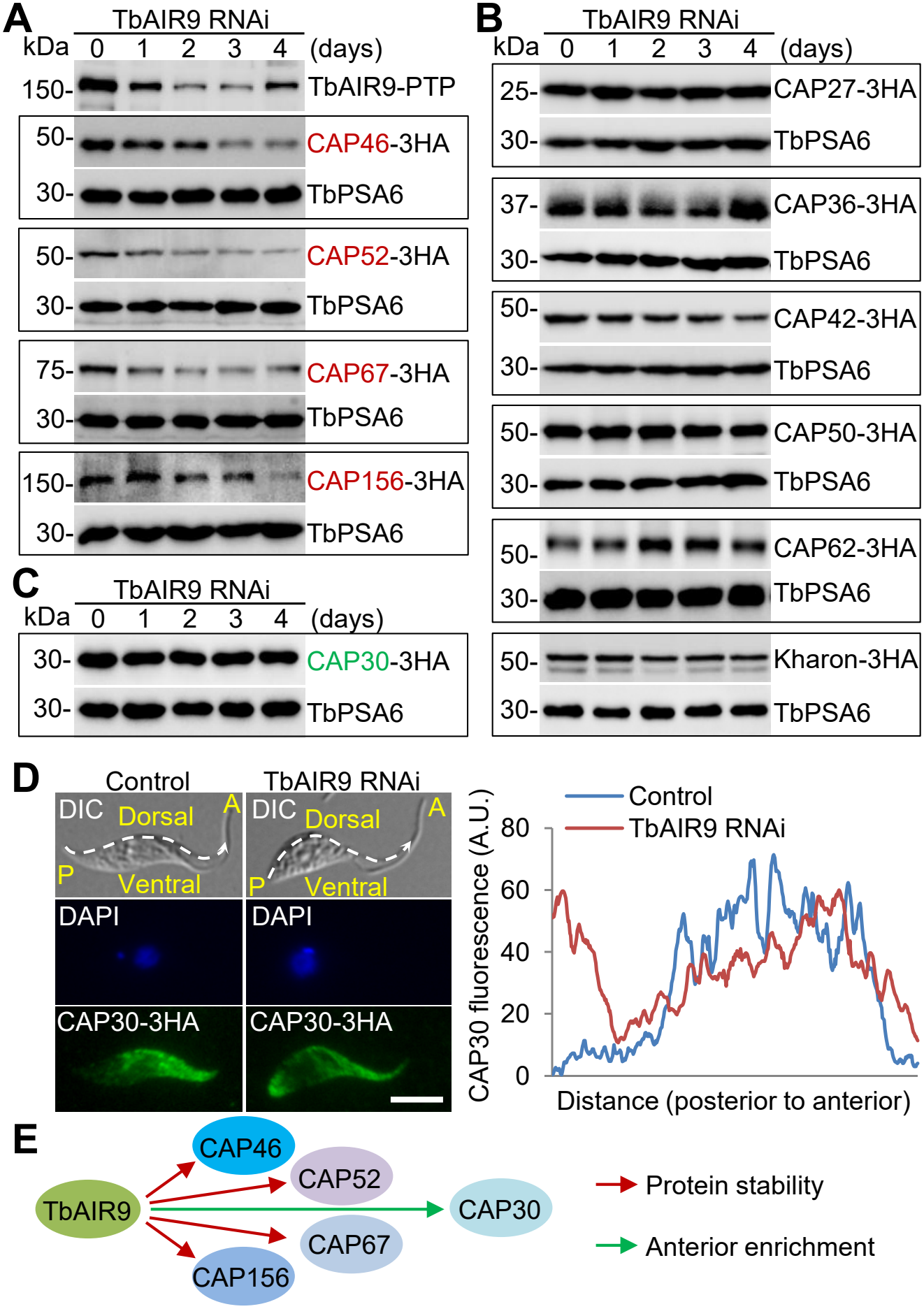
Effect of TbAIR9 depletion on the stability and subcellular distribution of other KLIF-proximal CAPs. (**A**). TbAIR9 depletion caused the destabilization of CAP46, CAP52, CAP67 and CAP156. TbPSA6 served as a loading control. (**B**). TbAIR9 depletion caused no detectable effects on CAP27, CAP36, CAP42, CAP50, CAP62, and Kharon. TbPSA6 served as a loading control. (**C, D**). TbAIR9 depletion caused no effects on CAP30 stability (**C**) but disrupted its distribution on the cytoskeleton (**D**). P: posterior; A: anterior. Scale bar: 5 µm. (**E**). Summary of the effect of TbAIR9 depletion on CAP30, CAP46, CAP52, CAP67, and CAP156.

### Effect of CAP50 knockdown and Kharon knockdown on the stability of CAPs

In *Leishmania mexicana*, Kharon forms a complex with KHAP1, a close homolog of *T. brucei* CAP50 (29). It is possible that Kharon and CAP50 may also form a complex and cooperate to promote cytokinesis in *T. brucei*. We thus investigated the potential effect of CAP50 knockdown on Kharon and the effect of Kharon knockdown on CAP50, as well as their knockdowns on other CAPs. Knockdown of CAP50 caused a gradual decrease of Kharon protein level (Fig. 4A, B), whereas knockdown of Kharon exerted no detectable effect on CAP50 protein level (Fig. 4C, D), suggesting that Kharon is dependent on CAP50 for maintaining its stability, but not vice versa. Additionally, knockdown of CAP50 caused a reduction in the protein level of CAP36, CAP42, CAP62, and TbAIR9 (Fig. 4), suggesting the requirement of CAP50 for maintaining the stability of these four CAPs. Unlike these four CAPs whose protein level was decreased after one or two days of RNAi, however, the protein level of CAP30 was decreased only after 3 days of RNAi (Fig. 4A). It is possible that the decrease in CAP30 protein level in CAP50 RNAi cells is due to non-specific, secondary effects; thus, CAP30 was not considered to be genuinely affected by CAP50 depletion. Overall, CAP50 is required to maintain the stability of Kharon, CAP36, CAP42, CAP62, and TbAIR9 (Fig. 4B).

**Figure 4.**
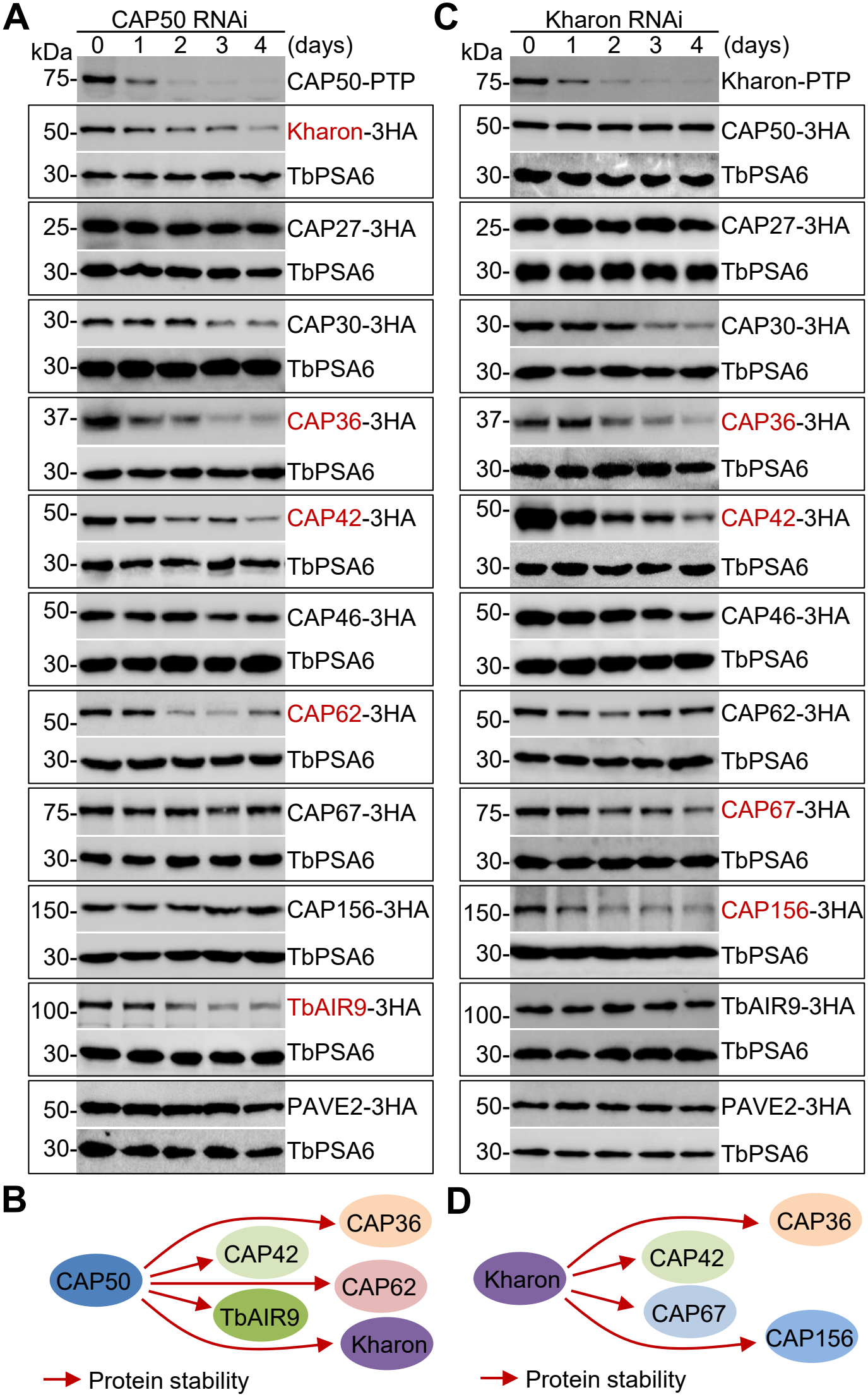
Effect of CAP50 and Kharon depletion on the stability of other KLIF-proximal CAPs. (**A**). CAP50 knockdown and its effect on the stability of other KLIF-proximal CAPs. TbPSA6 served as a loading control. (**B**). Summary of the effect of CAP50 depletion on CAP36, CAP42, CAP62, TbAIR9, and Kharon. (**C**). Kharon knockdown and its effect on the other KLIF-proximal CAPs. TbPSA6 served as a loading control. (**D**). Summary of the effect of Kharon depletion on CAP36, CAP42, CAP67, and CAP156.

We generated a Kharon RNAi cell line, which had strong growth defects when induced with tetracycline (Fig. S1D), and we then endogenously tagged the CAPs with a C-terminal triple HA epitope in the Kharon RNAi cell line. Knockdown of Kharon caused a reduction in the protein level of CAP36, CAP42, CAP67, and CAP156 (Fig. 4C), suggesting the requirement of Kharon for their stability. Knockdown of CAP50 and knockdown of Kharon exerted similar effects on CAP36 and CAP42, but had different effects on CAP62, CAP67, CAP156, and TbAIR9 (Fig. 4A, C), suggesting that CAP50 and Kharon have some shared CAPs and certain distinct CAPs as their downstream factors. Further, like the effect of CAP50 knockdown on CAP30, Kharon knockdown also caused the reduction of CAP30 protein level from day 3 of RNAi (Fig. 4C), which is also likely attributed to non-specific, secondary effects. Therefore, CAP30 was not considered to be genuinely affected by Kharon knockdown. Together, these results suggest that Kharon is required for maintaining the stability of CAP36, CAP42, CAP67, and CAP156 (Fig. 4D).

### Effect of CAP42 and CAP36 depletion on the stability of CAPs

The findings that CAP50 knockdown and Kharon knockdown both destabilized CAP36 and CAP42 (Fig. 4) and that CAP36 and CAP42 are both required for cleavage furrow ingression (23) prompted us to investigate the potential functional interplay between CAP36 and CAP42. Knockdown of CAP42 exerted no detectable effects on CAP36 protein level (Fig. 5A, B), but knockdown of CAP36 caused a reduction in CAP42 protein level (Fig. 5C, D), suggesting that CAP36 is required for maintaining the stability of CAP42, but not vice versa. Further, we investigated the potential effect of CAP42 knockdown and CAP36 knockdown on other CAPs, which were each epitope-tagged from one of their respective endogenous loci in the CAP36 RNAi cell line and the CAP42 RNAi cell line. Western blotting showed that CAP42 knockdown and CAP36 knockdown both caused a reduction in the protein level of CAP27, CAP156, and Kharon (Fig. 5A, C), suggesting that these three CAPs depend on CAP36 and CAP42 to maintain their stability. However, CAP42 knockdown caused a reduction in the protein level of CAP46, whereas CAP36 knockdown caused a reduction in the protein level of CAP62 (Fig. 5A-D), indicating that CAP42 is required for maintaining the stability of CAP46 and that CAP36 is required for maintaining the stability of CAP62. Together, these results suggest that CAP42 and CAP36 have some shared CAPs and distinct CAPs as their downstream factors.

**Figure 5.**
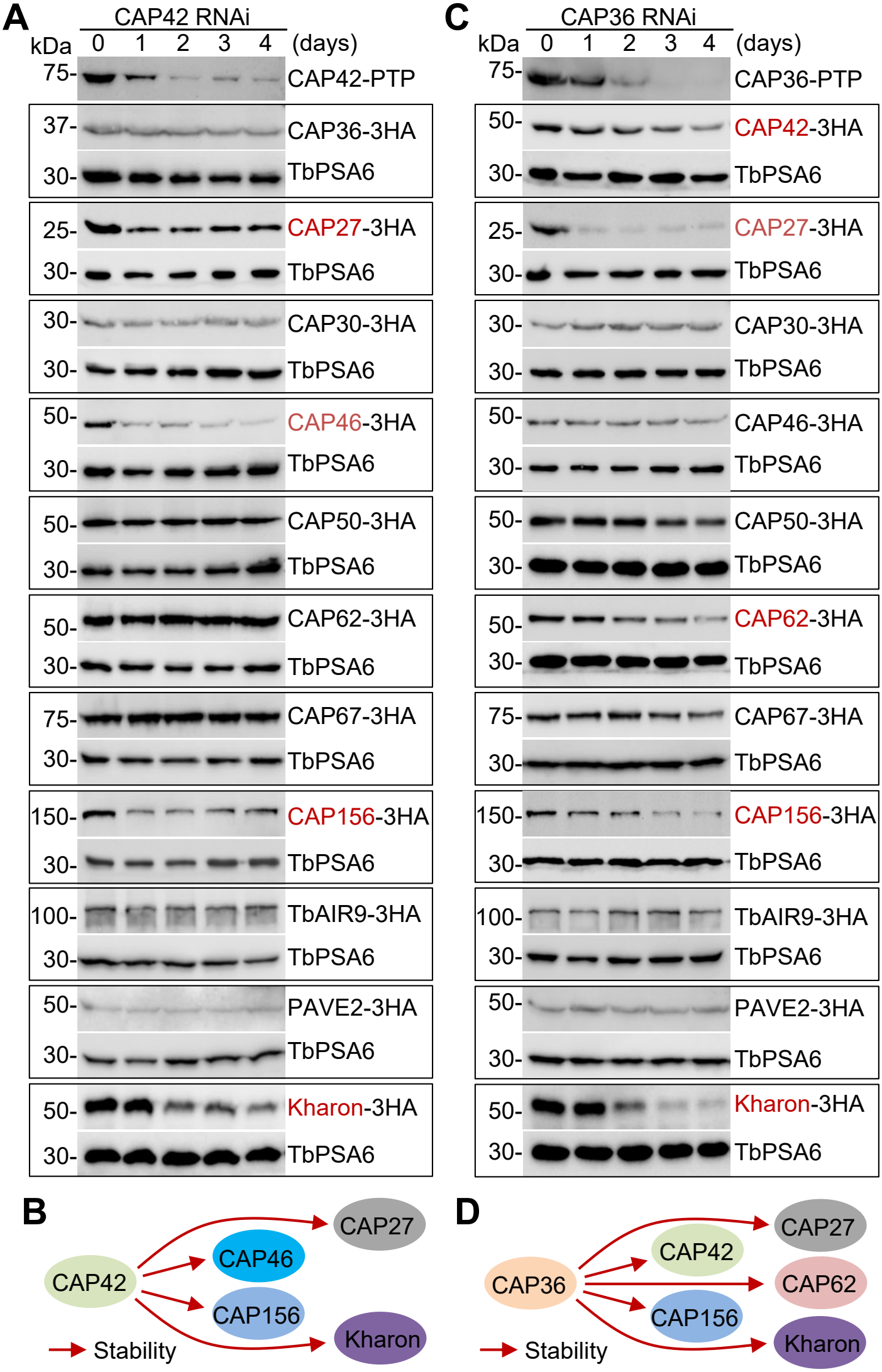
Effect of CAP42 and CAP36 depletion on the stability of other KLIF-proximal CAPs. (**A**). CAP42 knockdown and its effect on the stability of other KLIF-proximal CAPs. TbPSA6 served as a loading control. (**B**). Summary of the effect of CAP42 depletion on CAP27, CAP46, CAP156, and Kharon. (**C**). CAP36 knockdown and its effect on the stability of other KLIF-proximal CAPs. TbPSA6 served as a loading control. (**D**). Summary of the effect of CAP36 depletion on CAP27, CAP62, CAP156, Kharon, and CAP42.

### Identification of the *in situ* proximal interaction between CAPs by proximity ligation assay

The dependency of certain CAPs on the six essential cytokinesis-regulatory CAPs for their stability or cytoskeletal distribution (Figs. 2-5) prompted us to investigate whether these CAPs may interact *in vivo* in trypanosomes. To this end, we performed two sets of experiments, proximity ligation assay (PLA) and co-immunoprecipitation (co-IP), using trypanosome cell lines that co-express two endogenously epitope-tagged CAPs. In this and the next sections, the results from PLA and co-IP were presented, respectively. PLA uses two primary antibodies, which recognize the two proteins of interest, respectively, and two secondary antibodies coupled to oligonucleotides named PLA PLUS and MINUS probes, respectively. When the two proteins of interest are located within a 40nm radius, the PLA PLUS and MINUS probes will be ligated and then amplified by a DNA polymerase. Subsequently, the amplified DNA is hybridized with fluorochrome-conjugated oligos, which are detected by fluorescence microscopy (30, 31). A positive PLA signal detected for the two proteins of interest in the assay indicates that the two proteins of interest interact *in vivo* and *in situ* at certain subcellular locations in cells (30).

Using Co-IP, we previously identified an *in vivo* interaction between CAP46 and CAP52 in trypanosome cells (23); therefore, we tested the potential *in situ* interaction between the two proteins in trypanosome cells by PLA. CAP46 and CAP52 were endogenously tagged with a PTP epitope and a triple HA epitope, respectively, for PLA experiments. Multiple fluorescence foci (positive PLA signal) were detected at the anterior portion of the cell body (Fig. 6A), indicating the *in situ,* proximal interaction between CAP46 and CAP52 at these cytoskeletal locations. This is consistent with the enrichment of CAP46 and CAP52 in the anterior region of the cytoskeleton and the *in vivo* interaction between the two proteins (23). Having confirmed the *in situ* proximal interaction between CAP46 and CAP52 by PLA, we tested the potential *in situ* interaction between CAP46 and those CAPs that were affected by CAP46 RNAi (or CAP46-downstream CAPs) (Fig. 2). Out of the five CAP46-downstream CAPs, a positive PLA signal was detected for CAP46-CAP42 and CAP46-PAVE2 in the central region of the cytoskeleton and for CAP46-CAP67 in the anterior region of the cytoskeleton (Fig. 6A), the latter of which is consistent with the localization of CAP67 and CAP46 in the anterior region of the cytoskeleton (23). No PLA signal for CAP46-CAP62 was detected (Fig. 6A), likely because CAP62 mostly associates with the cytoskeleton in the hook complex region (23). Additionally, CAP46 was affected by TbAIR9 depletion (Fig. 3A) and PLA detected a positive signal for TbAIR9-CAP46 (Fig. 6B). Therefore, CAP46 has five CAPs (CAP42, CAP52, CAP67, PAVE2, and TbAIR9) as its *in situ* proximal interactors on the cytoskeleton.

**Figure 6.**
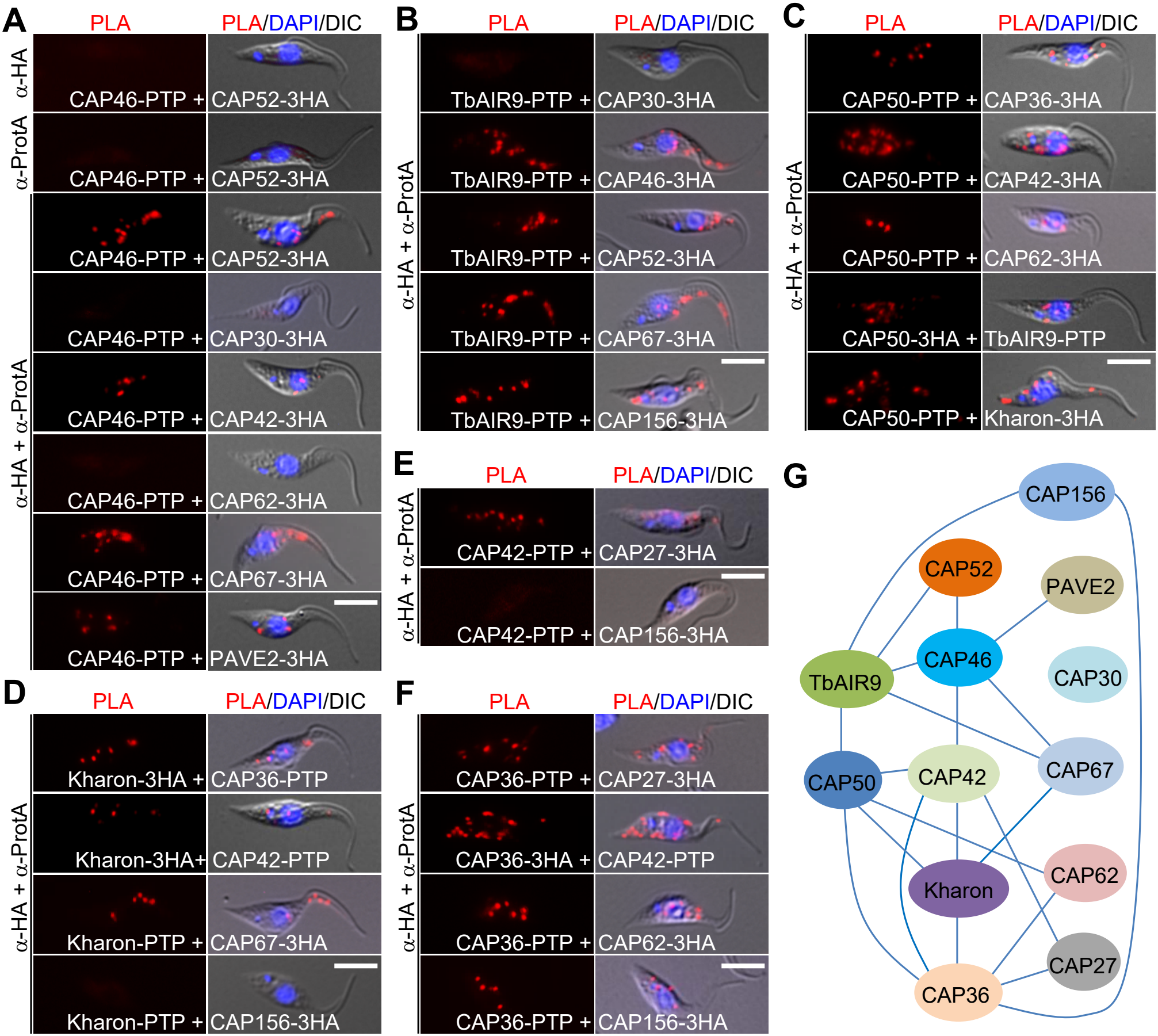
*In situ* interaction of the six essential cytokinesis-regulatory CAPs with their respective downstream CAPs. (**A**). PLA for CAP46 and the CAPs that are affected by CAP46 depletion. The CAP46-CAP52 complex served as a positive control. Scale bar: 5 µm. (**B**). PLA for TbAIR9 and the CAPs that are affected by TbAIR9 depletion. Scale bar: 5 µm. (**C**). PLA for CAP50 and the CAPs that are affected by CAP50 depletion. Scale bar: 5 µm. (**D**). PLA for Kharon and the CAPs that are affected by Kharon depletion. Scale bar: 5 µm. (**E**). PLA for CAP42 and the CAPs that are affected by CAP42 depletion. Note that CAP42’s *in situ* interaction with CAP46 and Kharon was tested in panels **A** and **D**, respectively. Scale bar: 5 µm. (**F**). PLA for CAP36 and the CAPs that are affected by CAP36 depletion. Note that CAP36’s *in situ* interaction with Kharon was tested in panel D. Scale bar: 5 µm. (**G**). Summary of the *in situ* proximal interaction among the CAPs tested in panels **A-F**.

We further investigated the potential *in situ* interaction between the other five essential cytokinesis-regulatory CAPs (TbAIR9, CAP50, Kharon, CAP36, and CAP42) and their respective downstream CAPs (Fig. 6B-F). TbAIR9 knockdown affected five CAPs (Fig. 3), and the PLA experiments testing TbAIR9 and these five CAPs detected a positive PLA signal for TbAIR9-CAP46, TbAIR9-CAP52, and TbAIR9-CAP67 in the anterior region of the cytoskeleton and for TbAIR9-CAP156 across the cytoskeleton (Fig. 6B), the former of which is consistent with the localization of CAP46, CAP52, and CAP67 in the anterior region of the cytoskeleton (23). However, no PLA signal for TbAIR9-CAP30 was detected (Fig. 6B), despite that CAP30 also localizes to the anterior region of the cytoskeleton. Because a positive PLA signal was also detected for CAP50-TbAIR9 (Fig. 6C), these results suggest that TbAIR9 has five CAPs (CAP46, CAP50, CAP52, CAP67, and CAP156) as its *in situ* proximal interactors on the cytoskeleton.

CAP50 knockdown affected five CAPs (Fig. 4A, B), and the PLA experiments testing CAP50 and these five CAPs detected a positive signal for all of them (Fig. 6C), suggesting that CAP50 has five CAPs (CAP36, CAP42, CAP62, TbAIR9, and Kharon) as its *in situ*, proximal interactors. Kharon knockdown affected four CAPs (Fig. 4C, D), and PLA detected a positive signal for Kharon-CAP36, Kharon-CAP42, and Kharon-CAP67, but not for Kharon-CAP156 (Fig. 6D). Because a positive PLA signal was also detected for CAP50-Kharon (Fig. 6C), these results suggest that Kharon has four CAPs (CAP36, CAP42, CAP50, and CAP67) as its *in situ* proximal interactors.

Knockdown of CAP42 affected four CAPs (Fig. 5A, B), and PLA detected a positive PLA signal for CAP42-CAP27 and CAP42-Kharon, but not CAP42-CAP156 (Fig. 6E). Because a positive PLA signal was detected for CAP46-CAP42 (Fig. 6A), CAP50-CAP42 (Fig. 6C), and CAP36-CAP42 (Fig. 6F), these results suggest that CAP42 has five CAPs (CAP27, CAP36, CAP46, CAP50, and Kharon) as its *in situ* proximal interactors. Finally, CAP36 knockdown affected five CAPs (Fig. 5C, D), and PLA detected a positive PLA signal for CAP36 and each of the five CAPs (Fig. 6D, F). Note that CAP36 and Kharon are interdependent for protein stability (Fig. 4C, D and Fig. 5C, D) and that their *in situ* interaction assessed by PLA was presented in Figure 6D. Additionally, a positive PLA signal was detected for CAP50-CAP36 (Fig. 6C). Therefore, CAP36 has six CAPs (CAP27, CAP42, CAP50, CAP62, CAP156, and Kharon) as its *in situ* proximal interactors.

In summary, the PLA experiments allowed us to uncover an *in situ* proximal interaction network of the six cytokinesis-regulatory CAPs and their respective downstream CAPs, which showed that these cytokinesis-regulatory CAPs interact extensively *in situ* on the cytoskeleton with each other and with other CAPs (Fig. 6G).

### Investigation of the *in vivo* interaction between the proximal interactors by co-immunoprecipitation

Having established the *in situ* proximal interaction between the six essential cytokinesis-regulatory CAPs and some of their downstream CAPs (Fig. 6), we performed co-IP to test their potential *in vivo* interaction in trypanosome cells. The trypanosome cell lines used for PLA experiments were used for co-IP, but only the CAPs that were identified as *in situ* proximal interactors (Fig. 6) were analyzed by co-IP. Out of the five *in situ* proximal interactors of CAP46 (Fig. 6A, B), PAVE2, in addition to CAP52 (23), was co-immunoprecipitated with CAP46 (Fig. 7A, B), suggesting that CAP46 also forms a complex with PAVE2 in trypanosomes. Given that CAP46 forms a complex with CAP52 (23) and that PAVE2 forms a complex with PAVE1 and TbAIR9, it remains unclear whether these proteins form a single large complex or forms separate complexes. Out of the five *in situ* proximal interactors of TbAIR9 (Fig. 6B, C), three CAPs (CAP52, CAP67, and CAP156) were each co-immunoprecipitated with TbAIR9 (Fig. 7B), suggesting that these CAPs interact with TbAIR9 *in vivo* in trypanosomes. Surprisingly, CAP46 was not co-immunoprecipitated with TbAIR9 (Fig. 7B), despite that it interacts with CAP52 *in vivo* (23). It is thus possible that CAP52 forms two separate protein complexes with CAP46 and TbAIR9, respectively.

**Figure 7.**
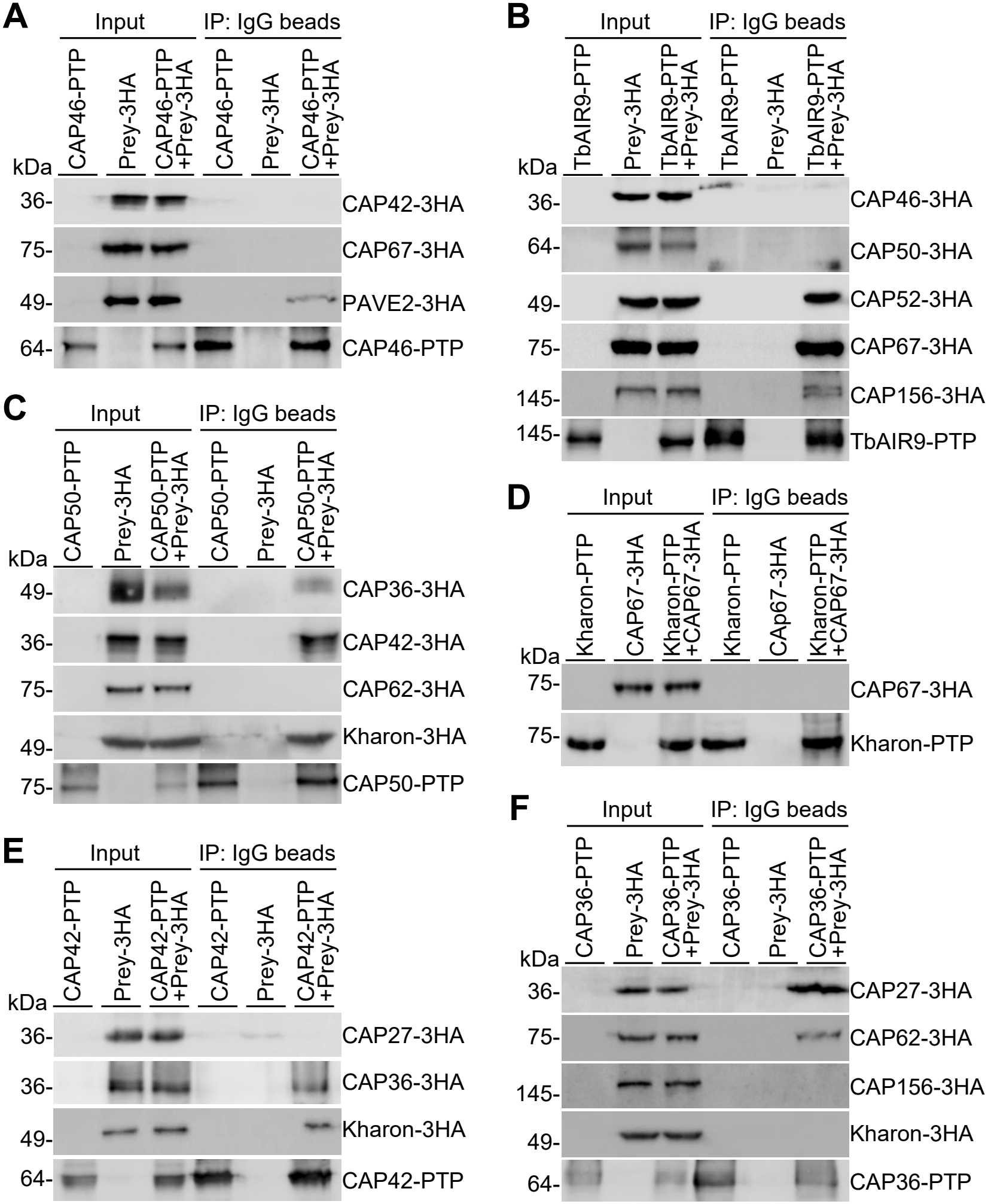
*In vivo* interaction of the six essential cytokinesis-regulatory CAPs with their respective downstream CAPs that show *in situ* interaction in PLA. (**A**). Co-IP to assess the interaction between CAP46 and its *in situ* proximal interacting proteins. (**B**). Co-IP to assess the interaction between TbAIR9 and its *in situ* proximal interacting proteins. (**C**). Co-IP to assess the interaction between CAP50 and its *in situ* proximal interacting proteins. Note that the *in vivo* interaction between CAP50 and TbAIR9 was tested in panel B. (**D**). Co-IP to assess the interaction between Kharon and its *in situ* proximal interactors. Note that the *in vivo* interactions between Kharon and CAP42 and between Kharon and CAP36 were tested in panels E and F, respectively. (**E**). Co-IP to assess the interaction between CAP42 and its *in situ* proximal interacting proteins. (**F**). Co-IP to assess the interaction between CAP36 and its *in situ* proximal interacting proteins.

Among the five *in situ* proximal interactors of CAP50 (Fig. 6C), three CAPs (CAP36, CAP42, and Kharon) were each co-immunoprecipitated with CAP50 (Fig. 7C), demonstrating that these three CAPs interact with CAP50 *in vivo* in trypanosomes. The findings that CAP50 and Kharon interact *in vivo* in trypanosomes (Fig. 7C) and that KHAP1, the *Leishmania* CAP50 homolog, and Kharon interact *in vivo* in *Leishmania mexicana* (29) suggest conserved functions for the two proteins in the kinetoplastid parasites. For the three proximal interactors of Kharon (Fig. 6D) other than CAP50 (Fig. 6C), CAP67 was not co-precipitated with Kharon (Fig. 7D), whereas CAP42, but not CAP36, was able to co-precipitate Kharon (Fig. 7E, F), suggesting that Kharon interacts with CAP42 *in vivo* in trypanosomes. In addition to CAP46, CAP50, and Kharon (Fig. 6A, C, D), CAP42 has two other proximal interactors, CAP27 and CAP36, of which CAP36 was co-immunoprecipitated with CAP42 (Fig. 7E). Because CAP50 can pull down Kharon and CAP42 (Fig. 7C) and CAP42 can pull down Kharon and CAP36 (Fig. 6E), it is possible that these four proteins may form a quadruple-protein complex, although we cannot rule out the possibility that they may form separate complexes.

Finally, among the four CAP36-proximal interactors (Fig. 6F) other than CAP50 (Fig. 6C) and Kharon (Fig. 6D), CAP42 was able to pull-down CAP36 (Fig. 7E), and CAP27 and CAP62 were co-immunoprecitated with CAP36 (Fig. 7F). Because CAP36 interacts with CAP50 *in vivo* (Fig. 7C), these results suggest that CAP36 interacts *in vivo* with CAP27, CAP42, CAP62, and CAP50 in trypanosome cells.

## Discussion

In this report, we carried out a systematic analysis of the cytokinesis-regulatory CAPs and other CAPs that were previously identified as KLIF-proximal proteins to determine their association with the cytoskeletal microtubules, their functional interplay, their *in situ* proximal interactions, and their *in vivo* interactions in the procyclic form of *T. brucei*. These results uncovered a sophisticated profile of functional dependency/interdependency among these essential cytokinesis-regulatory CAPs and their downstream CAPs (Fig. 8A). Including the functional interdependency between CAP46 and CAP52 reported previously by us (23), we have detected a total of 29 pairs of CAPs that exhibited functional dependency/interdependency (Fig. 8A), among which 12 pairs of CAPs interact *in vivo* in trypanosomes (Fig. 8B), 21 pairs of CAPs interact proximally (Fig. 6G), and 5 pairs of CAPs do not reside in close proximity (Fig. 6). Previous work also detected the *in vivo* interaction between TbAIR9 and PAVE2 (28); thus, a total of 13 pairs of CAPs interact *in vivo* in trypanosome cells. The functional dependency/interdependency between those CAP pairs that interact *in vivo* in trypanosome cells suggests that protein complex formation between these CAP pairs is necessary to maintain their protein stability, whereas the dependency/interdependency between those CAP pairs that either interact proximally or do not interact proximally suggests the contribution of secondary effects to their destabilization.

**Figure 8.**
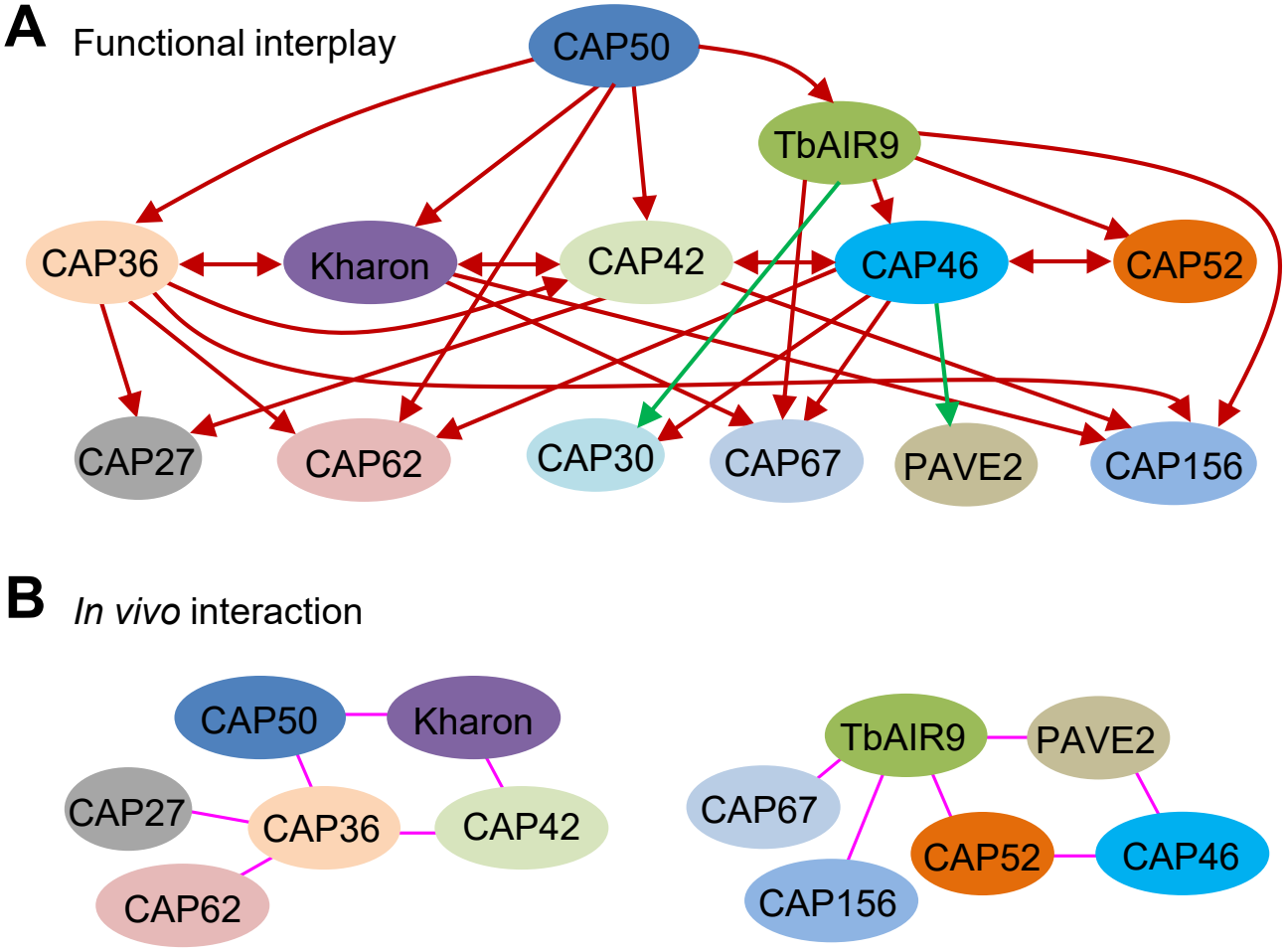
Summary of the functional interplay and *in vivo* interaction among the KLIF-proximal CAPs. (**A**). Summary of the functional interplay among CAPs. (**B**). Summary of the *in vivo* interaction among CAPs. Note that the *in vivo* interaction between CAP46 and CAP52 and between TbAIR9 and PAVE2 was reported previously.

Among the six essential cytokinesis-regulatory CAPs (CAP46, TbAIR9, CAP50, Kharon, CAP42, and CAP36) and CAP52, whose knockdown caused moderate growth defects and which interacts *in vivo* with the essential cytokinesis regulator CAP46, we observed an interdependency for protein stability between four pairs of CAPs, the CAP36-Kharon pair, the Kharon-CAP42 pair, the CAP42-CAP46 pair, and the CAP46-CAP52 pair (Fig. 8A), the last of which was reported previously (23). *In vivo* interaction was detected between Kharon and CAP42 (Fig. 7E) and between CAP46 and CAP52 (23), but not between CAP36 and Kharon (Fig. 7F) and between CAP42 and CAP46 (Fig. 7A). Thus, it is possible that complex formation between Kharon and CAP42 and between CAP46 and CAP52 is required for maintaining their stability, whereas the interdependency for protein stability between CAP36 and Kharon and between CAP42 and CAP46 is attributed to secondary effects.

We revealed a functional dependency for multiple CAPs on each of the six essential cytokinesis-regulatory CAPs (Fig. 8A). Two proteins (CAP42 and CAP156) are among the most affected proteins, with the stability of CAP42 depending on CAP36, CAP46, CAP50, and Kharon and the stability of CAP156 depending on CAP36, CAP42, Kharon, and TbAIR9 (Fig. 8A). Four proteins (CAP46, CAP62, CAP67, and Kharon) are each affected by three proteins, with the stability of CAP46 depending on CAP42, CAP52, and TbAIR9, the stability of CAP62 depending on CAP36, CAP46, and CAP50, the stability of CAP67 depending on CAP46, Kharon, and TbAIR9, and the stability of Kharon depending on CAP36, CAP42, and CAP50 (Fig. 8A). Moreover, four proteins (CAP27, CAP30, CAP36, CAP52) are each affected by two proteins, with the stability of CAP27 depending on CAP36 and CAP42, the stability of CAP30 depending on CAP46 and the cytoskeleton distribution of CAP30 depending on TbAIR9, the stability of CAP36 depending on CAP50 and Kharon, and the stability of CAP52 depending on CAP46 and TbAIR9 (Fig. 8A). Finally, TbAIR9 is only dependent on CAP50 for its stability, and CAP50 is not affected by the knockdown of any of the five cytokinesis-regulatory CAPs (Fig. 8A). These results appear to place CAP50 at the most upstream of these CAPs, and place TbAIR9 downstream of CAP50 but upstream of a subset of CAPs (CAP30, CAP46, CAP52, CAP67, CAP156, and PAVE2) (Fig. 8A). However, CAP50 and TbAIR9 do not interact *in vivo* in trypanosome cells (Fig. 7B); thus, the destabilization of TbAIR9 in CAP50 RNAi cells (Fig. 4A) is likely attributed to secondary effects. TbAIR9 interacts *in vivo* with CAP52, CAP67, and CAP156 (Fig. 7B), as well as PAVE2 (28), suggesting direct effects of TbAIR9 knockdown on the stability or the cytoskeletal distribution of its interacting partner proteins.

The results from the co-IP experiments suggest the presence of two separate CAP-interaction networks, one of which contains CAP50, CAP36, Kharon, CAP42, CAP27, and CAP62, and the other of which contains TbAIR9, CAP46, CAP52, CAP67, PAVE2, and CAP156 (Fig. 8B). Notably. these two CAP-interaction networks appear to corelate with the cellular function of their respective components. All the CAPs from the first CAP-interaction network, except for CAP62 whose function remains unknown, localize to the entire cytoskeleton and are each required for the resolution of the nascent posterior during cytokinesis completion, thereby impacting cleavage furrow ingression (Fig. 1A). Therefore, these CAPs may cooperate, through either functioning in protein complexes (Fig. 8B) or associating proximally with each other on the subpellicular microtubules and inter-microtubule crosslinking fibrils, to promote cleavage furrow ingression. Moreover, TbAIR9, CAP46, and CAP52 from the second CAP-interaction network localize to either the entire cytoskeleton (TbAIR9) or the entire cytoskeleton with the enrichment at the anterior and the dorsal edge of the cytoskeleton (CAP46 and CAP52) and are each required for positioning the cleavage furrow, thereby ensuring symmetrical cytokinesis (Fig. 1A). Because cleavage furrow ingression is initiated from the cell anterior, the enrichment of the CAP46-CAP52 complex at the anterior and the dorsal edge of the cytoskeleton agrees with its role in positioning the cleavage furrow. Because TbAIR9 knockdown destabilizes CAP46 and CAP52 (Fig. 3), it is possible that TbAIR9 exerts its role in cleavage furrow placement through maintaining the stability of the CAP46-CAP52 complex (Fig. 3). In this regard, TbAIR9 plays an indirect role in cleavage furrow positioning. Furthermore, PAVE2 and CAP156 from the second CAP-interaction network, both of which interact with TbAIR9 *in vivo,* are involved in posterior cytoskeleton morphogenesis (28) and cleavage furrow ingression (23), respectively. The functional difference between CAP156 and PAVE2 is correlated with their localization to distinct sub-domains of the cytoskeleton. CAP156 localizes to the entire cytoskeleton with the enrichment at the nascent posterior region during cytokinesis, whereas PAVE2 localizes to the entire cytoskeleton with the enrichment at the posterior and the ventral edge of the cytoskeleton (28). Thus, TbAIR9 may regulate multiple cellular processes, including cleavage furrow placement, through maintaining the spatial distribution of a subset of CAPs that have distinct localizations and functions (28) and maintaining the protein stability of another subset of CAPs that also have distinct localizations and functions (Fig. 3).

The functional interplay and the proximal *in situ* interaction among the CAPs from the two CAP-interaction networks (Figs. 7G and 8A) suggest extensive cross-talks between the two CAP-interaction networks, despite their distinct cellular functions. The most notable crosstalk is the protein stability interdependency and the proximal interaction between CAP42 and CAP46, but they do not form a stable complex *in vivo* (Fig. 7A) and they regulate cleavage furrow ingression and cleavage furrow placement, respectively (23). Thus, the distinct cytokinesis defects caused by their knockdowns in trypanosome cells suggest that the depletion of either one of the two proteins (CAP42 and CAP46) exerts dominant effects over that caused by the destabilization of the other protein in their respective RNAi cells. Another crosstalk is the protein stability dependency and the *in vivo* interaction between CAP50 and TbAIR9, but they regulate cleavage furrow ingression and cleavage furrow placement, respectively (23, 24). CAP50 knockdown does not affect cleavage furrow placement, despite causing the destabilization of TbAIR9, suggesting that CAP50 depletion exerts dominant effects over that caused by TbAIR9 destabilization in the CAP50 RNAi cells. An additional crosstalk is the dependency of CAP156, which is from the second CAP-interaction network, on CAP36, CAP42, and Kharon, which are from the first CAP-interaction network, for its protein stability (Fig. 8A), despite that it has *in situ* proximal interaction with CAP36 only (Fig. 6G). Notably, these four CAPs are all required for cleavage furrow ingression. Thus, CAP156 is downstream of the other three CAPs in regulating cleavage furrow ingression, although it is not an interacting partner of the possible quadruple-protein complex composed of CAP36, CAP42, Kharon, and CAP50 (Fig. 8B).

CAP30 is a notable exception among the CAPs characterized in this study in that it is destabilized by CAP46 knockdown and de-localized by TbAIR9 (Figs. 2 and 3), but it does not interact proximally with CAP46 and TbAIR9 (Fig. 6A, B). CAP30 has a distinct function from CAP46 and TbAIR9 (Fig. 1A); therefore, the knockdown of CAP46 and TbAIR9 apparently exerts dominant effects over that caused by the destabilization or de-localization of CAP30 in the CAP46 RNAi cells and the TbAIR9 RNAi cells.

Although we attempted to perform a systematic characterization of the functional interplay, the proximal interaction, and the *in vivo* interaction among the cytokinesis-regulatory CAPs, there are several caveats that should be noted. First, only the six essential cytokinesis-regulatory CAPs were characterized for the effect of their knockdown on other CAPs, but not those CAPs whose knockdown causes moderate growth defects or no growth defects (likely due to low RNAi efficiency). Therefore, we may have missed additional pairs of CAPs that have a functional dependency/interdependency. Second, PLA was only carried out to test the pairs of CAPs that a functional dependency/interdependency was detected, which may have missed additional pairs of CAPs that do not have a functional interplay but still interact proximally. Finally, co-IP was only performed to test the pairs of CAPs that have a functional dependency/interdependency and interact proximally, which may have missed additional pairs of CAPs that do not have a functional dependency/interdependency but still interact *in vivo* in trypanosomes. Nonetheless, the results from this systematic characterization of the cytokinesis-regulatory CAPs provided a comprehensive understanding of the physical and functional relationship among these proteins and their downstream CAPs and highlighted the complexity of the roles that the cytoskeleton and its associated CAPs play in promoting cytokinesis in *T. brucei*.

## Materials and Methods

### Trypanosome RNAi cell lines and trypanosome cell culture

RNAi cell lines for the cytokinesis-regulatory CAPs were generated using the *T. brucei* strain SmOx (32), which was cultivated at 27°C in the SDM-79 medium containing 10% heat-inactivated fetal bovine serum (MilliporeSigma) and 1.0 µg/ml puromycin, and the stem-loop RNAi construct pSL (33), which was derived from the pLew100 vector (34). To generate the stem-loop RNAi construct for CAP36, CAP42, TbAIR9, and Kharon, a 574-bp fragment (nt. 177-750) of CAP36, a 552-bp fragment (nt. 210-761) of CAP42, a 436-bp fragment (nt. 1868-2303) of TbAIR9, and a 493-bp fragment (nt. 357-849) of Kharon were each amplified by PCR and cloned, in opposite directions, into the *Hind*III/*Xho*I sites and the *Afl*II/*BamH*I sites of the pSL vector, generating pSL-CAP36, pSL-CAP42, pSLTbAIR9, and pSL-Kharon. These RNAi constructs were then used to transfect the SmOx cell line by electroporation. Transfectants were selected with 2.5 µg/ml phleomycin in addition to 1.0 µg/ml puromycin. Clonal cell lines were obtained by limiting dilution in a 96-well plate containing the SDM-79 medium supplemented with 20% heat-inactivated fetal bovine serum, 2.5 µg/ml phleomycin, and 1.0 µg/ml puromycin. RNAi was induced by incubating these RNAi cell lines with 1.0 µg/ml tetracycline. Two clonal cell lines for each of these RNAi cell lines were selected for growth defect analysis, but only one clonal cell line for each RNAi cell line was chosen for subsequent investigations.

The CAP46 RNAi cell line and the CAP50 RNAi cell line were generated previously in our lab (23) using the *T. brucei* strain 29-13 (34) and the pZJM RNAi construct (35). These two cell lines were cultured at 27°C in the SDM-79 medium supplemented with 10% heat-inactivated fetal bovine serum, 15 µg/ml G418, 50 µg/ml hygromycin B, and 2.5 µg/ml phleomycin.

### *In situ* epitope tagging of proteins in CAP RNAi cell lines

To endogenously tag the CAPs in each of the six RNAi cell lines, the PCR-based epitope tagging method (36) was used. CAP36, CAP42, CAP46, CAP50, TbAIR9, and Kharon were each tagged with a C-terminal PTP epitope at one of their respective endogenous loci in their respective RNAi cell line. Transfectants were selected with 10 μg/ml blasticidin and cloned by limiting dilution as described above. Subsequently, these RNAi cell lines were used to tag the other CAPs with a C-terminal triple HA epitope. Transfectants were selected either with 1.0 µg/ml puromycin for CAP46 RNAi cell line and CAP50 RNAi cell line or with 40 µg/ml G418 for CAP36 RNAi cell line, CAP42 RNAi cell line, TbAIR9 RNAi cell line, and Kharon RNAi cell line. Successful transfectants were cloned by limiting dilution as described above.

### Proximity Ligation Assay

The proximity ligation assay (PLA) was carried out using the Duolink^®^ *In Situ* PLA Detection kit (Cat#: DUO92008, MilliporeSigma) according to manufacturer’s instructions and our published procedures (37). Trypanosome cells expressing endogenously tagged CAPs were harvested by centrifugation, settled on glass coverslips, and fix with cold methanol (−20°C). After rehydration in PBS, the fixed cells were incubated in the Duolink^®^ blocking solution in a humidity chamber at 37°C for 60 minutes and then incubated with anti-HA and anti-Protein A antibodies with gentle agitation at room temperature for 1 h. Cells were washed two times with 1 × Buffer A at room temperature, and then probed with the Duolink^®^ *In Situ* PLA Probe anti-Rabbit PLUS (#DUO92002, MilliporeSigma) and the Duolink^®^ *In Situ* PLA Probe anti-Mouse MINUS (#DUO92004, MilliporeSigma) in a humidity chamber at 37°C for 1 h. Subsequently, cells were washed two times with 1× Buffer A at room temperature, incubated with the DNA ligation solution at 37°C for 30 min, and then incubated with the DNA amplification solution in a humidity chamber at 37°C for 100 min. Finally, cells were washed two times with 1× Buffer B and one time with 0.01× Buffer B before being mounted on the Duolink^®^ *In Situ* mounting medium containing DAPI for imaging under a fluorescence microscope.

### Co-immunoprecipitation and western blotting

Trypanosome cells expressing C-terminally PTP-tagged and triple HA-tagged CAPs from one of their respective endogenous loci were lysed in 0.3 ml immunoprecipitation buffer (25 mM Tris-HCl, pH 7.4, 100 mM NaCl, 1 mM DTT, 0.07% NP-40, 5% glycerol, and protease inhibitor cocktail) by sonication. Cell lysate was cleared by centrifugation at the highest speed in a microcentrifuge, and the supernatant was incubated with 10 μl settled IgG Sepharose beads (GE Healthcare) with gentle rotation at 4°C for 30 min. The IgG Sepharose beads were washed five times with the immunoprecipitation buffer. Immunoprecipitated proteins were eluted with 10% SDS, separated by SDS-PAGE, transferred onto a PVDF membrane, and immunoblotted with anti-HA monoclonal antibody (clone HA-7, H9658, Sigma-Aldrich, 1:5,000 dilution) to detect the triple HA-tagged protein, and anti-protein A polyclonal antibody (anti-ProtA; P3775, Sigma-Aldrich, 1:5,000 dilution) to detect the PTP-tagged protein.

The CAP RNAi cell lines expressing PTP-tagged CAPs and triple HA-tagged CAPs were induced with 1.0 µg/ml tetracycline for up to 4 days. Cell samples were collected every day, lysed by boiling in 1x SDS-PAGE sampling buffer, separated by SDS-PAGE, transferred onto a PVDF membrane, and immunoblotted with either anti-Protein A polyclonal antibody or anti-HA monoclonal antibody. The PVDF membrane was stripped and re-immunoblotted with anti-TbPSA6 polyclonal antibody, which detects the 20S proteasome subunit protein TbPSA6 and serves as a loading control.

### Immunofluorescence microscopy

Trypanosome cells were harvested by centrifugation, washed once with PBS, and then adhered to the glass coverslip at room temperature for 30 min before being fixed with cold methanol (−20°C) for 30 min. The fixed cells were rehydrated with PBS at room temperature for 10 min and then incubated in the blocking buffer (3% BSA in PBS) at room temperature for 30 min. Cells on the glass coverslip were incubated with FITC-conjugated anti-HA monoclonal antibody (Clone HA-7, H7411, Sigma-Aldrich, 1:400 dilution) at room temperature for 60 min, washed three times with PBS, air dried, and then mounted in the VectaShield mounting medium (Vector Laboratories) containing DAPI. Immunostained cells were imaged with an inverted microscope (model IX71, Olympus) equipped with a cooled CCD camera (model Orca-ER, Hamamatsu) and a PlanApo N 60 x 1.42 NA lens. Images were acquired using the Slidebook software (Intelligent Imaging Innovations, Inc.) and processed in Photoshop (Adobe, Inc). Measurement of fluorescence intensity was performed using the ImageJ software.

### Negative stain immunogold electron microscopy

Whole-mount cytoskeleton of trypanosome cells was prepared according to published procedures (4, 38). Trypanosome cells expressing triple HA-tagged CAPs were harvested by centrifugation, washed twice with PBS, settled onto freshly charged carbon and Formvar-coated grids, and then incubated with PEME buffer containing 1% Nonidet P-40 and 1 M KCl for 5 min. Cells on the grids were fixed with 2% paraformaldehyde for 20 min, neutralized with 50 mM glycine (pH 2-3) for 5 min, and incubated with the blocking buffer (3% BSA in PBS) for 30 min at room temperature. Cells on the grids were immunostained with anti-HA monoclonal antibody (MilliporeSigma, 1:200 dilution) at room temperature for 1 h, washed three times with PBS, and then incubated with the 10 nm gold-conjugated anti-mouse IgG (MilliporeSigma, Cat#: G7652, 1:40 dilution) at room temperature for 1 h. Grids were washed three times with PBS for 10 min each. Cells on the grids were fixed with 2.5% glutaradehyde at room temperature for 30 min, washed three times with ddH_2_O for 15 min each, and stained with 0.1% uranyl acetate for 20 sec at room temperature. The grids were air dried and imaged using a JEOL JEM-1400 transmission electron microscope equipped with a Gatan CCD camera at 120 kV.

## Acknowledgements

This work was supported by the NIH R01 grants AI101437, AI118736 and AI195838 to Z. L.

## Author contributions

**Phu Van Nguyen:** Methodology, Visualization, Investigation, Formal analysis, Writing – Reviewing and Editing. **Huiqing Hu**: Methodology, Visualization, Investigation, Writing – Reviewing and Editing. **Qing Zhou:** Methodology, Visualization, Writing – Reviewing and Editing. **Ziyin Li**: Conceptualization, Supervision, Project administration, Funding acquisition, Writing – Original Draft; Writing – Reviewing and Editing.

---

**Figure S1.**
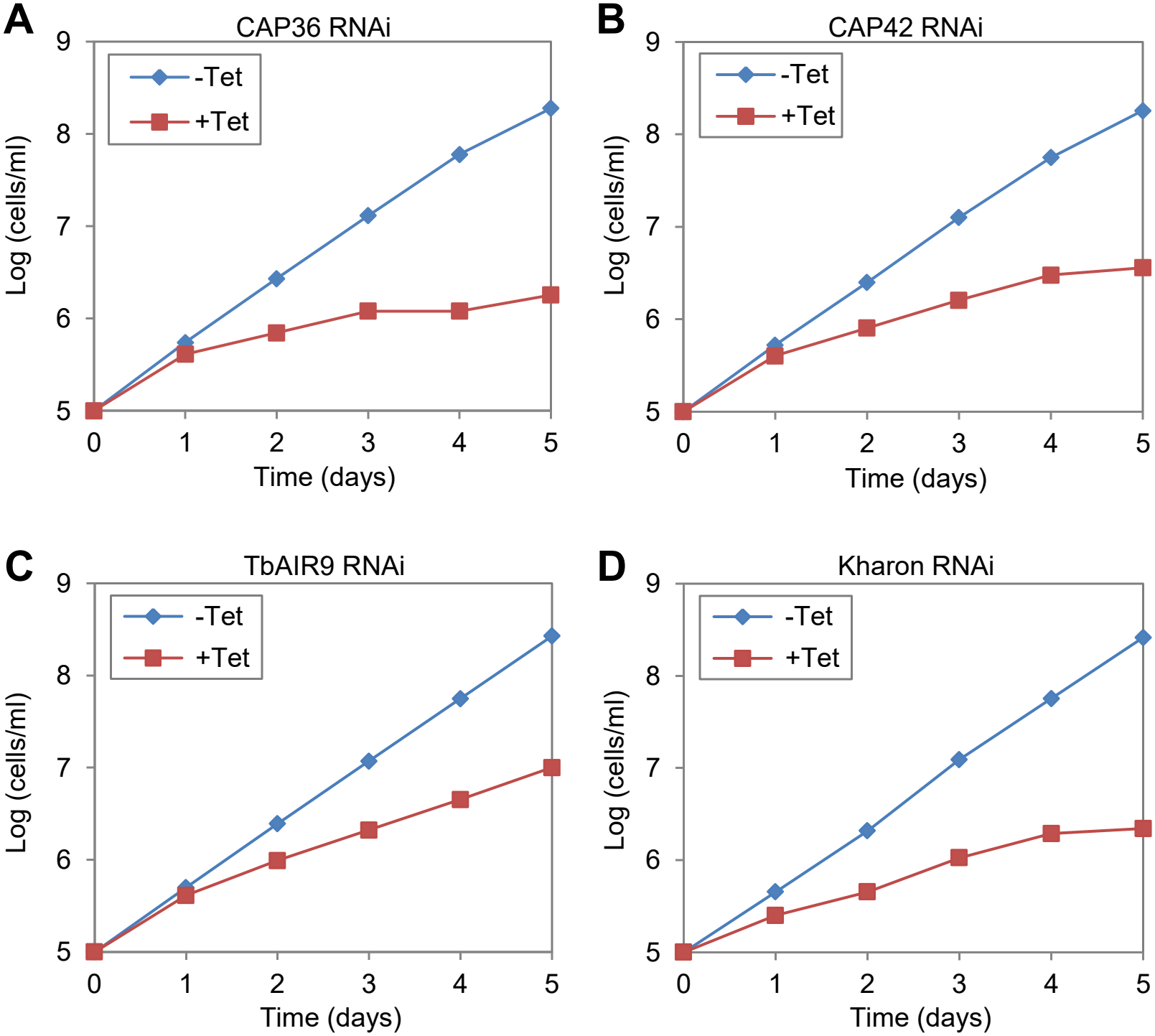
Knockdown of CAP36, CAP42, TbAIR9, and Kharon in the procyclic form of *T. brucei* by RNAi. Shown are the growth curves of the CAp36 RNAi (**A**), CAP42 RNAi (**B**), TbAIR9 RNAi (**C**), and Kharon RNAi (**D**) in the absence or presence of tetracycline (Tet).

